# Mettl16 regulates U6 snRNA function through m^6^A-dependent and independent mechanisms in *Drosophila*

**DOI:** 10.64898/2026.12.20.775566

**Authors:** Wuqiang Huang, Juan Gong, Dongsheng Han, Xiaoyan Tan, Jing Xie, Rituparna Das, Yuan W Tian, Roland Arnold, Qiwei Huang, Tao Hong, Matthias Soller, Yikang S. Rong

**Author notes:** Co-corresponding authors Matthias Soller, Yikang Rong.

## Abstract

The U6 small nuclear RNA (snRNA) is at the catalytic centre of the splicing reaction that removes introns from pre-mRNA. Among the mechanisms regulating U6 function is N^6-^methylation of a conserved A base catalysed by Fionna/Mett10/Mettl16 methyltransferase. Loss of Mettl16 has been studied in multiple organisms, but how this modification contributes to U6 functions is not well understood.

*Drosophila Mettl16*^null^ mutants, although viable, exhibit growth, neurological and reproductive defects. Moreover, we uncovered a dose-dependent interaction between *Mettl16* and U6 by rescue of fertility. Steady state levels of U6 are reduced in *Mettl16* mutants, and consistent with partial loss of U6, we show that splicing efficiency of constitutive introns is significantly affected without large or specific changes in alternative splicing. An RNA-independent interaction between Mettl16 and U6 capping-enzyme Amus supports U6 stability and catalytically-inactive Mettl16 rescues developmental and reproductive functions, suggesting an unrecognized layer of U6 regulation beyond the m^6^A modification.

## Introduction

*N6*-methyladenosine (m6A) is one of the most abundant internal modifications of eukaryotic mRNA and is required for mRNA processing, including pre-mRNA splicing, mRNA stability and translation (Roignant and Soller 2017). In mammals and many other metazoans, the major mRNA m6A writer is the METTL3/14 methyltransferase complex, which recognizes the DRACH consensus motif and is involved in many pathways, including alternative splicing, development, and behavior (Haussmann et al. 2016; Lence et al. 2016; Kan et al. 2017; Balacco and Soller 2019). In contrast, METTL16 belongs to a distinct branch of the m6A methyltransferase family (Warda et al. 2017) and its loss in mice is early embryonic lethal with severe effects on gene expression (Mendel et al. 2018). Interestingly, phenotypes in plants and *C. elegans* are less severe (Wang et al. 2022; Shen et al. 2024). Compared with the broad substrate range of Mettl3/14, Mettl16 recognizes a stem-loop structure in U6 snRNA and the human MAT2A/SAM synthetase transcript (Pendleton et al. 2017; Warda et al. 2017; Doxtader et al. 2018; Mendel et al. 2018; Aoyama et al. 2020; Mendel et al. 2021; Hunter et al. 2023; Ju et al. 2023).

U6 snRNA contributes a core part of the spliceosome (Didychuk et al. 2018). In human Mettl16 methylates adenosine 43 (A43) in U6 snRNA, which is within the highly conserved AC**A**GA region that base-pairs with the 5 splice site during pre-mRNA splicing (Pendleton et al. 2017; Warda et al. 2017; Didychuk et al. 2018; Aoyama et al. 2020). The location of this modification suggests that METTL16 mediated m6A could directly affect 5 splice site recognition. Indeed, analysis of splicing defects in *S. pombe* mutants suggest that 5’ splice sites with no or limited U5 snRNA base-pairing together with a Mettl16 modifiable A at position four of the intron (BBH-A class, whereby B is C, G or T and H is A, C or T) are disproportionally affected (Ishigami et al. 2021). In addition, analysis of alternative splicing defects in plant and *C. elegans* Mettl16 mutants shows that m6A in U6 snRNA influences 5 splice sites choice in the context of two competing splice sites. In particular, an adenosine at position four of the intron is preferred by m6A methylated U6 snRNA in the absence of U5 base-pairing (Parker et al. 2022; Parker et al. 2023; Shen et al. 2024; Parker et al. 2025). Genetic and transcriptomic analyses both in *C. elegans* and human cells further showed that loss of METTL16 and mutating the endogenous A positions can suppress these splicing defects (Shen et al. 2024). Together, these findings establish a conserved role for METTL16 dependent U6 snRNA methylation in 5 splice site recognition.

On the other hand, METTL16 may act beyond m6A deposition. In mammalian cells, METTL16 has been reported to promote translation independently of its methyltransferase activity through interactions with translation initiation factors and ribosomal RNA (Su et al. 2022; Wang et al. 2023). These results suggest that METTL16 can regulate mRNA processing through both catalytic and non-catalytic mechanisms. However, whether these methyltransferase-independent activities contribute to U6 snRNA function in pre-mRNA splicing remains unclear.

A concurrent study in *Drosophila* established that loss of Mettl16 results in developmental delays, infertility and motor dysfunctions, and suggested a genetic interaction with the U6 locus. Moreover, loss of Mettl16 was accompanied by diverse changes in alternative splicing. On the other hand, *Drosophila* Mettl16 does not regulate SAM synthase expression (Song et al. 2026).

Here, we further establish that Mettl16 disruption is associated with growth control and neurological defects resulting in impaired motor functions in addition to fertility defects. Moreover, Mettl16 maintains U6 snRNA abundance in *Drosophila*. We show that loss of *Mettl16* functionally reduces U6 snRNA levels. Intriguingly, *Mettl16* mutant phenotypes can be rescued by increasing levels of U6 snRNA despite lacking the conserved m6A modification. Importantly, catalytically dead Mettl16 improves U6 snRNA abundance, splicing efficiency and fertility. These findings distinguish the catalytic and non-catalytic activities of Mettl16 and suggest that Mettl16 supports spliceosome function through both m6A-dependent modification of U6 snRNA and a methyltransferase-independent manner. On the other hand, alternative splicing of SAM synthase pre-mRNA is not affected in *Drosophila Mettl16* mutants.

## Results

### Loss of *Mettl16* results in growth, reproductive and neurological defects in *Drosophila*

*Mettl16* is ubiquitously expressed in *Drosophila*, although expression levels are increased in the larval nervous system, adult head and female gonads (Figures S1A and B). Moreover, U6 snRNA levels differ between tissues and are increased in fat body, which is also unanticipated for other core spliceosomal components (Figure S1C)(Lu and Matera 2014). To investigate the function of Mettl16 in *Drosophila*, we generated two independent loss-of-function alleles of *Mettl16* (*CG7544*) by Crispr/Cas9 mutagenesis (*Mettl16^gj1^* and *Mettl16^26-2^*, Figure 1A), containing small deletions that introduce frameshifts within the coding sequence. Both mutants are semi-viable trans-heterozygous to a chromosomal deficiency (*Mettl16^gj1^*/*Df(2R) Exel7135*: 61%, n=178 and *Mettl16^26.1^*/*Df(2R)Exel7135*: 58.7%, n=165).

**Figure 1:**
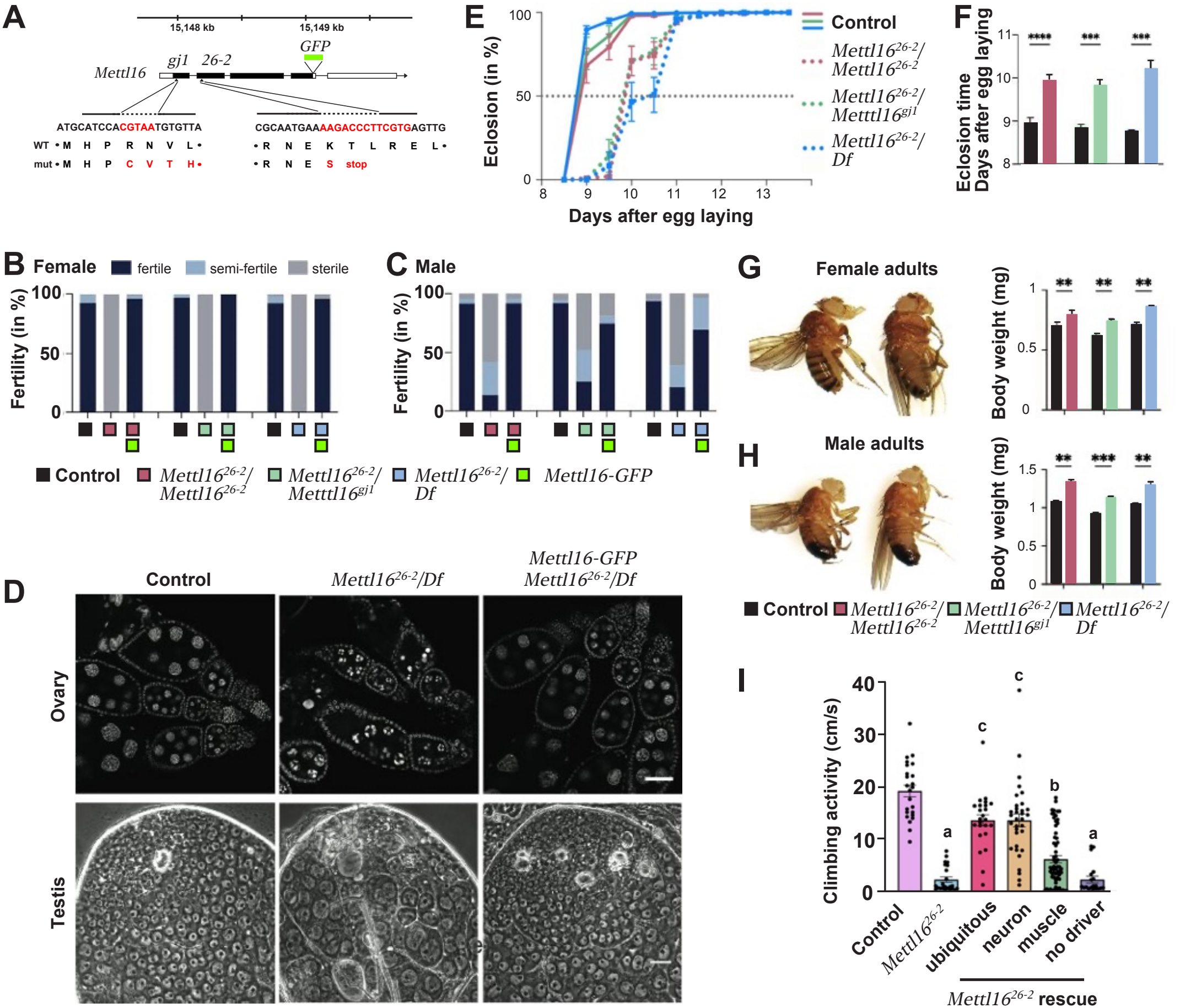
Mettl16 is required for development, body size and fertility in *Drosophila*. (A) Schematic model of the *Mettl16* locus and alleles used in this study. Open and filled boxes indicate untranslated and coding regions, respectively, and genomic DNA including introns are shown as lines. The *26-2* and *gj1* alleles are indicated with arrows and the GFP tag is indicated with a green box. (B-D) Fertility scores of female (B) and male (C) *Mettl16* loss of function mutants and rescue with *Mettl16-GFP* and representative images of ovaries (top) and testes (bottom) from control (*Mettl16^26-2^/+*), *Mettl16* mutants (*Mettl16^26-2^/Df*) and *Mettl16* mutant rescue with *Mettl16-GFP* (D). Scale bars, 50 μm for ovaries and 20 μm for testes. (E-F) Developmental time after egg laying is shown as means with standard error. (G-H) Representative images of adult males and females of (*Mettl16^26-2^/+*) and *Mettl16* mutants (*Mettl16^26-2^/Df*) and body weight shown as means with standard error. (I) Locomotion was assessed by negative geotaxis assays shown as mean climbing (cm/s) in age matched female flies (mean± SE, n=30) by one-way ANOVA followed by Bonferroni’s multiple comparisons test (a: p≤0.0001 vs. wild type, b: p=0.05 vs mettl16 mutants, c: p≤0.0001 vs mettl16 mutants). Expression of *UAS Mettl16* in *Mettl16^26-2^/Df* was done with *daGAL4* (ubiquitous), *elavC155GAL4* (neuronal) and *MhcGAL4* (muscle).

*Mettl16* loss of function results in complete sterility in females and partial sterility in males (Figure 1B and C). A genomic *Mettl16* construct rescues sterility completely in both sexes (Figures 1B and C). In females, loss of *Mettl16* results in the arrest of oogenesis at early to mid-stages (Figure 1D). Male *Mettl16* mutants showed signs of meiotic defects (Figure 1D). Additionally, we observed a significant delay in development (Figures 1E and F) but an increase in body weight indicative of growth defects in the absence of *Mettl16* (Figures 1G and H). In the genomic *Mettl16* rescuing construct, we also inserted a GFP tag at the C-terminus of Mettl16 (Figure 1A), and this construct rescues fertility defects (Figures 1B-D).

We further noticed mobility defects in *Mettl16* mutants. We quantified this phenotype in negative geotaxis assays (Figure 1I) and found that compared to wild type *Mettl16* mutant flies were severely impaired in their ability to climb. Ubiquitous expression of *UAS Mettl16* with *daughterlessGAL4* (*daGal4*) largely restored climbing performance. Importantly, neuronal expression of *Mettl16* with *elavC155GAL4* substantially rescued the phenotype, whereas muscle expression by *MhcGAL4* only marginally rescued the climbing defects, suggesting that although *Mettl16* loss affects several tissues, its requirement in the nervous system may contribute mostly to neuromuscular activity defects.

### Mettl16 is both necessary and sufficient for m6A modification of U6 in *Drosophila*

Consistent with human expression and co-transcriptional m6A installation in U6 snRNA (Warda et al. 2017), Mettl16-GFP was predominantly nuclear (Figure 2A). To validate whether U6 snRNA is a substrate of Mettl16 in *Drosophila*, we first reconstituted enzymatic in vitro reactions using recombinant wildtype Mettl16 or catalytically dead Mettl16 (Mettl16^CD^) proteins to incubate individually with in vitro transcribed U6 snRNA, an RNA with U6 sequence in reverse (R-U6), or a U6 snRNA with a mutated m6A site (A->G). With a commercial anti-m6A antibody, we showed that Mettl16 robustly methylates U6 snRNA and only does so in the presence of the methyl donor S-adenosylmethionine (SAM), whereas catalytically dead Mettl16^CD^ protein does not, with or without SAM (Figures 2B-D). Notably, methylation was undetectable when the predicted m6A methylation site was mutated to G, supporting that the Mettl16-dependent modification site is conserved. We next investigated the in vivo situation. Consistent with the biochemical assay, the U6 associated m6A signal was strongly reduced in Mettl16 loss of function alleles and catalytically dead Mettl16 flies (Mettl16^CD^), but restored by the Mettl16-GFP genomic transgene (Figure 2E). Together, our data are consistent with other systems, that Mettl16 methylates the conserved site in U6 snRNA across organisms.

**Figure 2:**
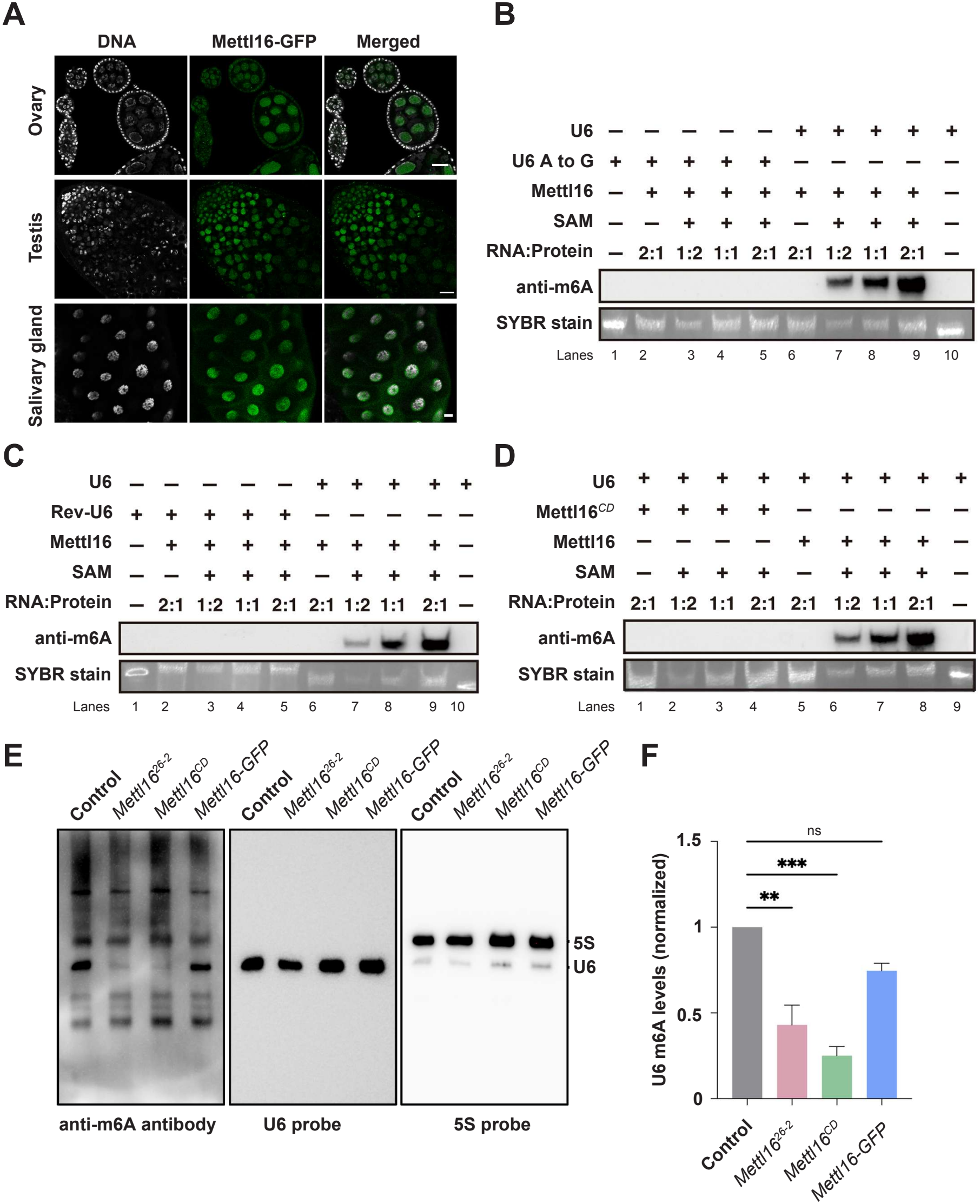
Mettl16 directly methylates m6A of U6 snRNA. (A) Representative confocal images showing GFP-tagged Mettl16 localization in ovaries, testes, and salivary glands. GFP is shown in white and DNA is in green. Scale bars are 20 μm. (B–D) In vitro methylation assays using recombinant Mettl16 and in vitro-transcribed U6 snRNA substrate. Reaction components and RNA/protein ratios are indicated above each lane. Wild type U6 snRNA was compared with a U6 snRNA carrying an A-to-G mutation in the m6A methylation site (B), antisense U6 snRNA (R-U6, C) or catalytically dead Mettl16^CD^ (D). Reactions lacking SAM or protein served as controls. RNA methylation was detected with an anti-m6A antibody, and SYBR staining shows the RNA level in each reaction. (E-F) Northern blots probed with anti-m6A antibody (left), U6 snRNA (middle) or 5S rRNA (right) probes in wild type (*Mettl16^26-2^/+*), Mettl16 mutant (*Mettl16^gj1^/Mettl16 Df*), catalytically dead *Mettl16* (*Mettl16^CD^*) and *Mettl16* rescue line (*Mettl16^GFP^*). A quantification of means with the standard error is shown in E (n=3, ** p<0.01 and *** p<0.001).

### Mettl16 marginally affects alternative splicing

The m6A modification of U6 snRNA has been associated with the regulation of alternative splicing in *C. elegans* and *plants* (Parker et al. 2022; Parker et al. 2023; Shen et al. 2024). Accordingly, we analysed RNA seq data for differences in alternative splicing in *Drosophila* (Figure 3 and Table S1). Most prominently we find changes in skipped exons (24, Figure 3A), 5′ and 3′ alternative splice sites (25 and 12, Figures 3B and C), alternative last exon and multiple last exon (8 and 21, Figures 3D and E). Only a small number of genes were found with significant changes for annotated retained exon (8, Figure 3F), mutually exclusive exons (5, Figure 3G) and complex internal splicing (10, Figure 3H). Notably, genes coding for structural components of the cell, neuronal and metabolism gene appear as differentially alternatively spliced genes between wild type and *Mettl16^26-2^* mutants (Figure 3).

**Figure 3:**
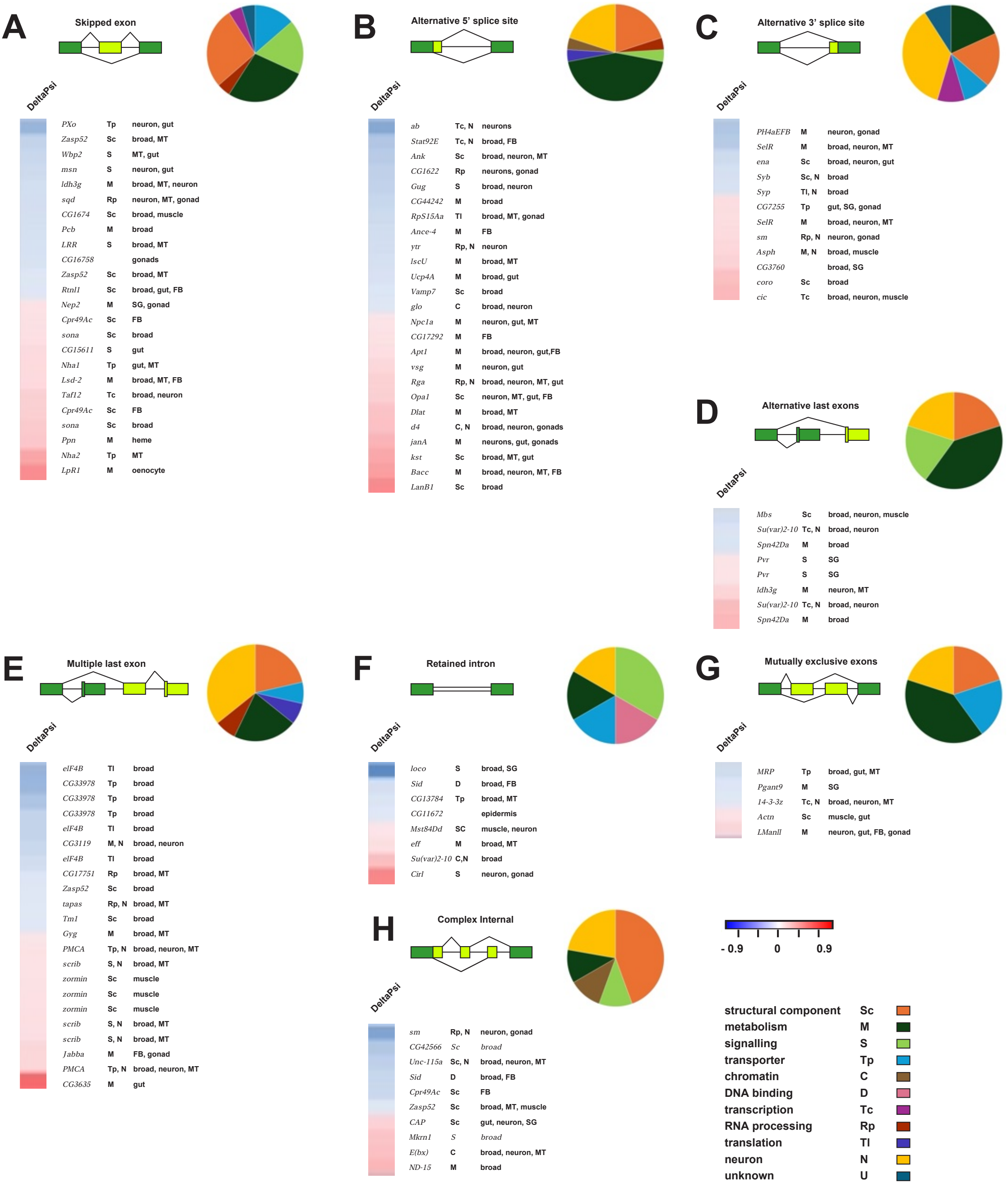
Loss of *Mettl16* marginally affects alternative splicing regulation. (A-F) List of alternative spliced genes according to splicing type for skipped exon (A), 5′ (B) and 3′ (C) alternative splice sites, alternative last exon (D), multiple alternative last exon (E), retained intron (F), mutually exclusive exon (G) and complex internal splicing (H). Gene names and functional categories are shown to the right with tissue expression determined by FlyAtlas Anatomy Microarray and Fly Cell Atlas single-cell RNA-Seq. (broad: non-specific tissue expression, MT: malpighian tubule, FB: Fat body, SG: salivary gland). Negative (blue) and positive (red) ΔPsi scores with a 0.15 cut off are shown.

Using the same RNA seq data, we assessed the impact of *Mettl16* loss on gene expression. Compared to wild type flies we find 118 up- and 108 down-regulated genes (Figure S2 and Table S2). Intriguingly, uncharacterized genes, which characteristically just have a CG-number and have not been given another name (currently 41% of 17422 genes in the genome) are prevalent among both down- (54%, 58 of 108) and up- regulated genes (60%, 71 of 118). A GO analysis revealed a notable enrichment for genes with roles in immune response and metabolism in down-regulated and for cell structure in up-regulated genes (Figure S2).

### Mettl16 genetically interacts with the U6 snRNA locus in a dose-dependent manner

In *Mettl16* loss of function mutants, we noticed reduced U6 snRNA levels on Northern blots (Figures 2E). To follow this initial observation up, we used multiple approaches to evaluate the effect of loss of *Mettl16* on the steady state levels of U6 snRNA. First, Northern blots on total RNA revealed a significant reduction of U6 in the mutant larvae, male and female adults (Figure 4A). Secondly, quantitative RT-PCR produced confirming results (Figure S3A-C). Lastly, we performed fluorescent RNA in situ hybridization (RNA-FISH) analysis with a U6 probe on ovaries (Figure S3D), which strengthens the conclusion that Mettl16 is required for maintaining normal U6 snRNA levels.

**Figure 4:**
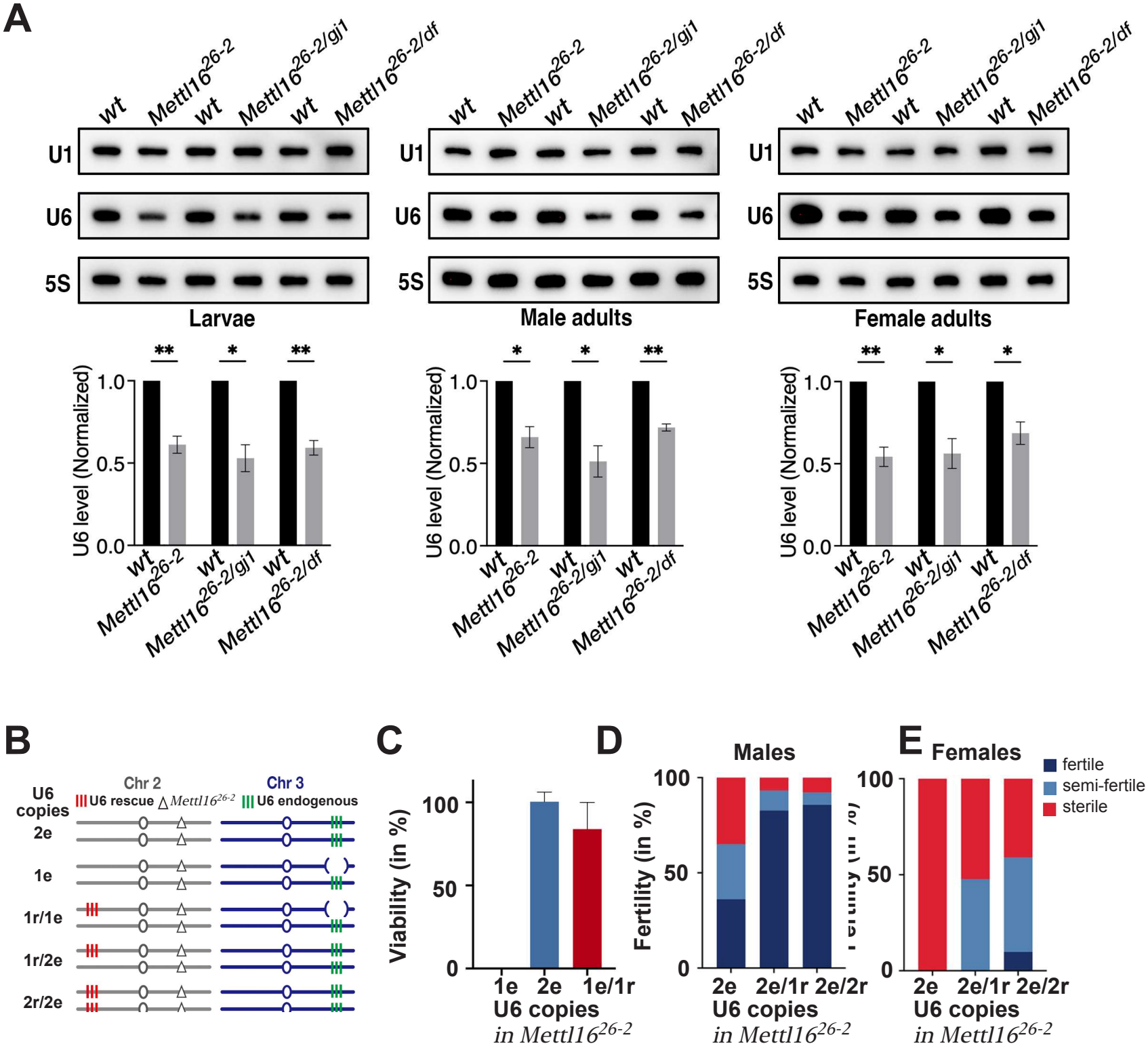
Mettl16 mutants have reduced U6 levels and are sensitive to U6 snRNA gene dose. (A) Northern blots showing U6 snRNA levels in 3^rd^ instar larvae (left), male (middle) and female (right) adult flies of wild type (*Mettl16^26-2^/+*) and *Mettl16* allelic combinations as indicated. A quantification of means with the standard error is shown (n=3, * p<0.05, ** p<0.01 and *** p<0.001). (B) Schematic illustrating U6 snRNA copy number in the endogenous locus (e, green) or provided rescue transgene (r, red). (C) Viability of *Mettl16* mutants carrying reduced endogenous U6 snRNA dosage (1e), the normal endogenous dosage (2e), or reduced endogenous dosage supplemented with a U6 snRNA transgene (1e/1r) is shown as percentage of control viability. (D-E) Fertility of male and female mettl16 mutants carrying the normal U6 snRNA dosage or one or two additional transgenic U6 snRNA dosage units, designated 2 copies U6, 3 copies U6 and 4 copies U6, respectively. Bars show the proportions of fertile, weakly fertile and sterile flies.

To examine the functional relationship between Mettl16 and U6 snRNA dosage, we first reduced the copy number of U6 snRNAs using a chromosomal deficiency that removes the three U6 snRNA copies and additional genes in the *Drosophila* genome (Figure 4B). Homozygous *Mettl16^26-2^* mutants with only one copy of this deficiency were lethal (n>300) (Figure 4C). Adding a genomic construct containing only the three U6 snRNA genes (Figure 4B) rescued viability confirming that dose dependency maps to the U6 snRNA locus (Figure 4C). Moreover, increasing the copy number of the U6 locus to three or four restored fertility of *Mettl16^26-2^* mutants, particularly in females in which viable progeny were recovered in comparison to the total oogenesis arrest in *Mettl16^26-2^* mutants with a normal U6 gene dosage (Figures 4D and E).

Using Northern blots, we investigated whether adding an extra copy of U6 increases U6 levels in *Mettl16* mutants, but we obtained mixed results (Figure S4E). Since extra copies of U6 genes functionally improve *Mettl16* mutants’ reproductive capacity without a strong enhancement on the level of the snRNA, we anticipate compensatory mechanisms to account for adjustment of U6 snRNA levels.

### Loss of Mettl16 impairs constitutive splicing

Since alternative splicing does not appear to be greatly affected in Mettl16 mutants (Figure 3), yet *Mettl16* mutant phenotypes are rescued by extra copies of U6 snRNA (Figure 4), we were prompted to test for a general effect of Mettl16 on splicing by analysing constitutively spliced exons using exon junction reads. In mutant third instar larvae we find a significant increase of intron retention in constitutively spliced exons compared to control larvae, which is most pronounced in shorter introns ≤500 nt (Figure 5A and Table S3).

**Figure 5:**
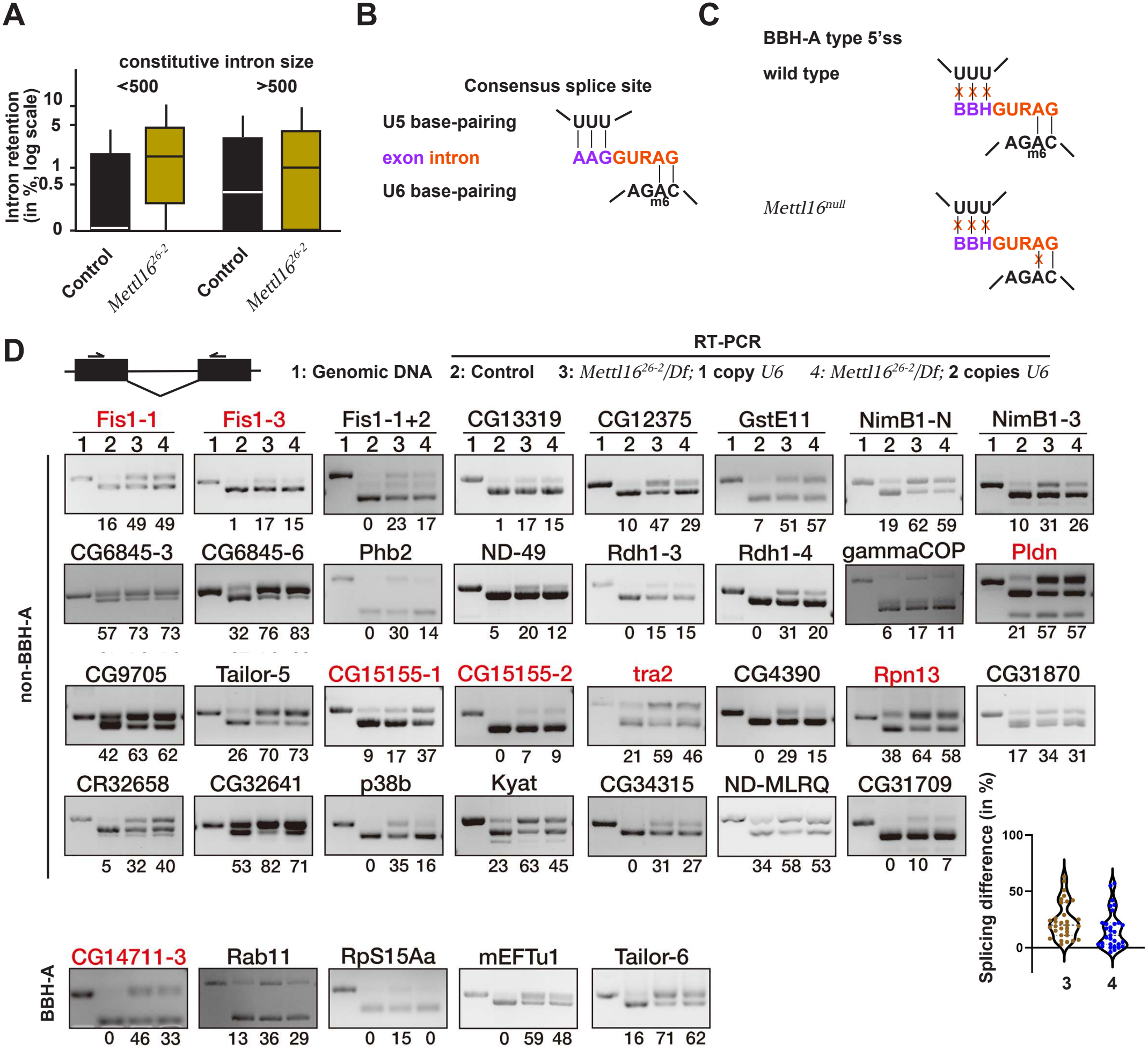
Mettl16 increases splicing efficiency of constitutive exons dependent on U6 snRNA dose. (A) Analysis of intron retention for constitutively spliced exons of ≤500 (left, n=20104, p<0.0001) or ≥500 base pairs length (right, n=2915, p<0.001) control and Mettl16 null mutants. (B) Schematic of base-pairing of U5 and U6 snRNA to a 5′ consensus splice site. (C) Schematic of base-pairing in of BBH-A type 5’ splice sites in wild type (top) and Mettl16 mutants (bottom). Absence of base pairing is indicated by a red cross. (D) RT-PCR analysis of representative genes compared to genomic DNA PCR from control, *Mettl16^26-2^/Df; 1 copy U6* and *Mettl16^26-2^/Df* (2 copies) flies comparing constitutive exon splicing of non BBH-A (top) and BBH-A (bottom) type introns. Percent un-spliced is shown at the bottom.

Both U5 and U6 have base-pairing at 5′ splice sites (Wahl et al. 2009; Wilkinson et al. 2020). For U6 snRNA base-pairing strength is increased if position four of the intron is a Mettl16 methylated m6A (Figure 5B). For 5’ splice sites with the consensus sequence of AAG<u>GURAG</u> (intron underlined), U5 will base-pair with AAG for stabilization, while for introns with the non-consensus sequence BBH<u>GURAG</u> (B: C, G or T and H: A, C or T) U5 has no base-pairing (BBH-type, Fig 5C). In this situation, m6A at position 4 is thought to become essential for stabilization as it can base-pair with A in the pre-mRNA (BBH-A type, Fig 5C) and results in significantly lower intron retention in wild type compared to *Mettl16* null mutants (Figure S4), but preferentially for short introns. When splitting the analysis of constitutive splicing for the nucleotide identity at intron position 4, which preferentially pairs with m6A in U6 snRNA, an A is preferred in BBH-type introns (Figure S4 and Table S3).

Detailed analysis for intron retention revealed 35 from 1625, 40 from 2910 and 191 from 10340 introns with retention of 20 % or more for AAG, BBH and the remaining introns (Table S3), but an A at position four is the preferred nucleotide for all (69%, 88% and 75% for AAG, BBH and the remaining introns, respectively, Table S3). RT-PCR analysis further supported this observation that splicing of randomly picked constitutive introns is only marginally affected in *Mettl16 null* mutants independent whether they are BBH-A or BBH-T type (Figure S5A and B).

We then analysed those genes with intron retention for functional associations. While a GO analysis for these genes with intron retention did not result in an enrichment after FDR correction, we find a significant enrichment of genes preferably expressed in the third instar larval CNS compared to controls (minimum intron retention level: 10%, P-value < 3e-4, FDR 0.005), but not in other tissues (P-value 0.317, FDR 0.99).

We then evaluated whether removal of one copy of U6 would affect intron retention in *Mettl16 null* mutants for representative Mettl16 sensitive constitutively spliced introns (Figure 5C). For constitutively spliced introns of the non-BBH-A type where U5 can base-pair, intron retention is enhanced if only one copy of U6 is present (Figures 5D top and S5C). Removal of one copy of U6 did not enhance intron retention in BBH-A type constitutively spliced introns (Figures 5C bottom and S5C). Therefore, loss of Mettl16 has a negative effect on general splicing consistent with our results suggesting that the mutants suffer a partial loss of U6 functions.

### Mettl16 associates with the U6 capping factor Amus

Amus is the *Drosophila* U6 snRNA capping enzyme adding a methyl group to first of the three phosphates preceding the first nucleotide of U6 snRNA (Peng et al. 2023). The U6 snRNA cap is required for its stability, but how capping relates to Mettl16 directed installation of m6A in U6 snRNA has not been explored. Since a higher dosage of U6 snRNA compensates for loss of Mettl16, we hypothesised that Mettl16 might interact with Amus and aid capping and stabilization of U6 snRNA.

Immunoprecipitation (IP) with flies expressing GFP-tagged Mettl16 brought down Amus (Figure 6A) and vice versa (Figure 6B), suggesting that Mettl16 and Amus associate in vivo. We further examined this interaction using GST pull-down and yeast two-hybrid assays. Here, Amus associated with GST-tagged Mettl16 in near stoichiometric amounts (Figure 6C). Mutating the putative interaction site of Mettl16 with Amus as in the Mettl16^5G^ variant abolished the interaction with Amus (Figure 6C). Mettl16 also interacted with Amus in a yeast two-hybrid assay (Figure 6D). Therefore, results from multiple approaches are consistent with a direct interaction between Mettl16 and Amus without the necessary participation of U6 snRNA, but how disruption of this interaction affects m6A metabolism and U6 functions in vivo awaits further investigation.

**Figure 6.**
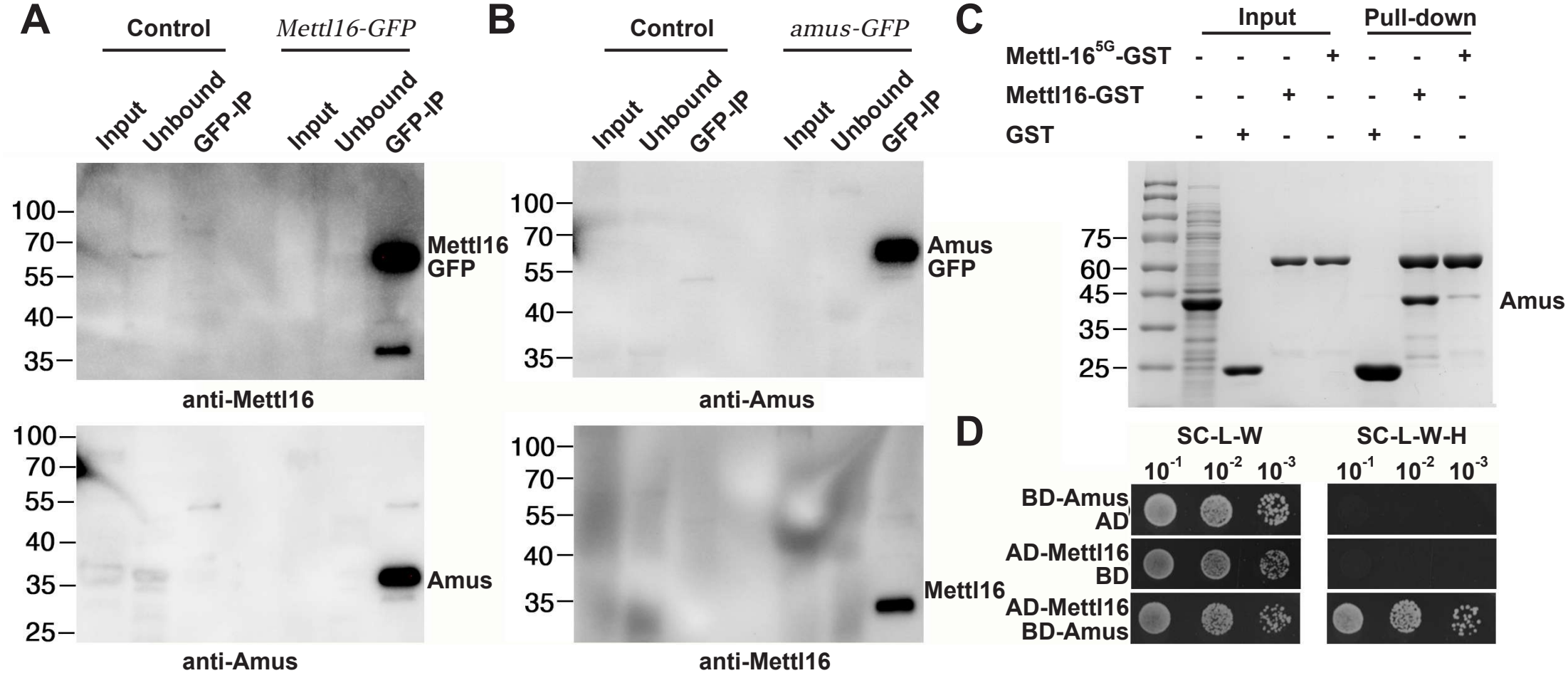
Mettl16 interacts with the U6 snRNA capping factor Amus. (A-B) GFP immunoprecipitation from wild type, *Mettl16-GFP* and *Amus-GFP* samples followed by western blotting probed with anti-Mettl16 and anti-Amus antibodies as indicated. (C) GST pull-down assay comparing GST alone, GST-tagged wild type Mettl16 and mutated GST-tagged Mettl16^5G^. Input and pull-down fractions are shown, and the position of Amus is indicated. (D) Yeast two-hybrid analysis of the Mettl16/Amus interaction. Yeast expressing the indicated activation-domain (AD) and DNA-binding-domain (BD) fusion combinations were spotted at serial dilutions onto synthetic complete medium lacking leucine and tryptophan (SC−L−W) or leucine, tryptophan and histidine (SC−L−W−H). Empty-vector combinations served as controls.

### Mettl16 can function independently of its enzymatic activity

Given the role of Mettl16 in U6 snRNA capping through association with Amus, we wondered whether this function required Mettl16’s catalytic activity or whether Mettl16 could exert a critical role in stabilizing U6 snRNA without the participation of its enzymatic function. Fertility as a key read-out was restored in catalytically dead *Mettl16^CD^* mutants compared to the *Mett16* loss of function allele (Figure 7A). Moreover, U6 snRNA levels were significantly increased (Figures 7B and C). Both results supported our proposition.

**Figure 7.**
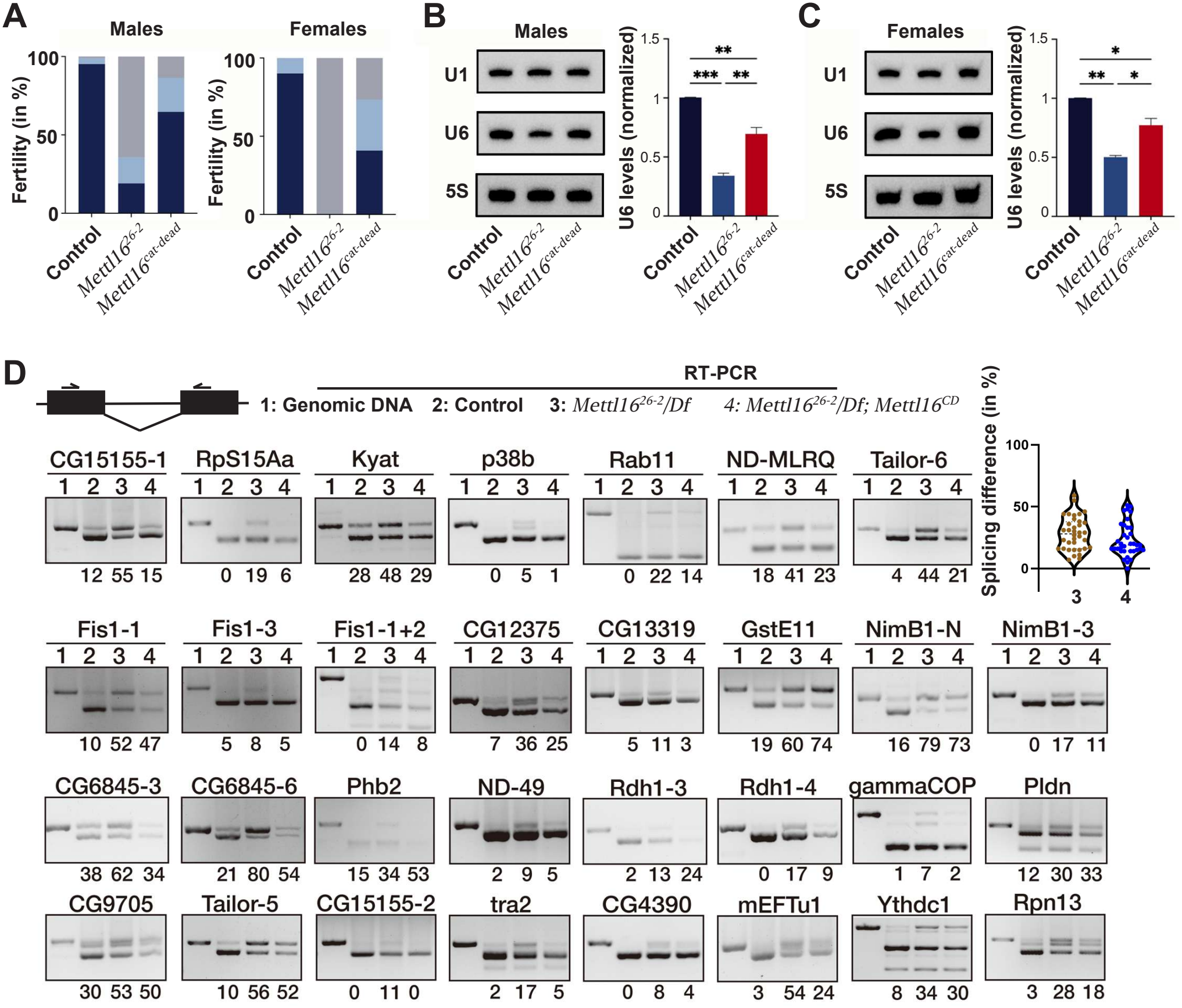
Catalytically dead Mettl16 partially restores fertility, U6 abundance and splicing. (A) Fertility scores of female and male wild type (*Mettl16^26-2^/+*), Mettl16 mutant (*Mettl16^26-2^*) and *Mettl16* catalytically dead (*Mettl16^CD^*). Dark blue, light blue and grey indicate fertile, weakly fertile and sterile flies, respectively. (B and C) Northern blots and quantification depicting means with the standard error (n=3, * p<0.05, ** p<0.01 and *** p<0.001) of relative U6 snRNA abundance in adult males (B) and females (C) of wild type (*Mettl16^26-2^/+*), Mettl16 mutant (*Mettl16^26-2^*), and catalytically dead *Mettl16* (*Mettl16^CD^*). U1 snRNA and 5S rRNA are shown alongside U6 snRNA. Statistics were analyzed by one-way ANOVA, P<0.05. (D) RT-PCR analysis of representative genes compared to genomic DNA PCR from control (*Mettl16^26-2^/+*), *Mettl16* mutant (*Mettl16^26-2^*), and *Mettl16* Catalytically dead (*Mettl16^CD^*) flies.

Using the RT-PCR assay, we tested the effect of losing just the catalytic capacity of Mettl16 on splicing of representative constitutively spliced introns controlled by Mettl16 (Figure 5D). As shown in Figures 7D, in *Mettl16* null mutants, splicing of the selected constitutive exons were reduced, whereas presence of the catalytically dead *Mettl16^CD^* genomic construct rescued this splicing defect for some of the selected introns (e.g. CG15155, p38b, Tailor-6, tra2), indicating a methyltransferase-independent role of Mettl16 in splicing regulation. However, this rescuing effect is not complete so that the splicing of some of those introns remained defective despite the presence of the Mettl16^CD^ protein. This is not unexpected as the introduction of the Mettl16^CD^ to the null mutants significantly but only partially rescue fertility (Figure 7A).

### Mettl16’s role in splicing regulation of SAM synthase is not conserved in *Drosophila*

A full understanding of the function of Mettl16 requires the identification of RNA targets other than U6, which would also help understand the partial rescuing effects that we observed when we increased the U6 dosage or introduced a catalytically dead *Mettl16* mutation. The other known target of Mettl16 is the pre-mRNA of SAM synthase (*sam-S*) in humans and *C. elegans* (Pendleton et al. 2017; Mendel et al. 2021). Remarkably, the alternative spliced intron in *sam-S* that is controlled by the worm Mett10 enzyme is also present in *sam-S* of *Drosophila melanogaster* (Figure S6).

We first set out to investigate whether the splice site in *sam-S* identified as a Mettl16 methylation target is modified by the *Drosophila* enzyme in vitro. Using the same in vitro methylation assay that we developed for monitoring U6 methylation, we were unable to detect m6A modification while the control reaction with U6 was robust (Figure S6A). Therefore, we ruled out a potential Mettl16 target at *sam-S* in vitro. We used RT-PCR to investigate whether the splicing of this *sam-S* alternative intron is affected by the loss of Mettl16, but we obtained no evidence that is the case (Figure S6B-C).

## Discussion

Previous studies have reported U6 snRNA as a conserved substrate of METTL16 (Ishigami et al. 2021). In human cells, METTL16 methylates A43 within the conserved AC**A**GAGA region of U6, which participates in 5′ splice-site recognition during pre-mRNA splicing (Pendleton et al. 2017; Warda et al. 2017), which is now also confirmed for *Drosophila* (Song et al. 2026). Our in vitro assays validate that *Drosophila* Mettl16 directly methylates U6 snRNA. Beyond its role in methylation, we also show that Mettl16 is required to maintain U6 snRNA abundance. Loss of *Mettl16* reduced steady-state levels of U6 snRNAs and resulted in a strong genetic interaction with U6 snRNA gene dosage resulting in lethality when only one copy of the U6 snRNA cluster is present, which could be rescued by U6 snRNA transgenes. Together, these findings suggest that reduced U6 snRNA levels contribute to the developmental and reproductive defects in *Mettl16* mutants. Intriguingly, Mettl16 is also required in mice for spermatogonial differentiation (Ma et al. 2024; Gu et al. 2025). The incomplete rescue of fertility indicates that increasing U6 snRNA dosage is not sufficient to restore all *Mettl16* functions. This likely reflect defects caused by the absence of m6A modification on other Mettl16 targeted RNAs, and additional functions of *Mettl16* in reproduction indicated by Mettl16 m6A methylated targets recognised by YTH m6A reader proteins (Gu et al. 2025; Zhang et al. 2026).

The role in splicing for m6A in U6 snRNA has been demonstrated in several organisms (Ishigami et al. 2021; Parker et al. 2022; Parker et al. 2023; Shen et al. 2024). In our study, *Mettl16* loss affected several classes of alternative splicing events, but given the prevalence of alternative splicing a relatively small number was significantly affected. Given the importance of U6 snRNA dose it is possible that m6A exerts primarily a fine-tuning function. This is consistent with functions of other mRNA methyltransferases in *Drosophila*. Knock-out mutants of the main mRNA methylation pathways, which are internal m6A and 2′-*O*-ribose methylation mediated by the Mettl3 complex or CMTr enzymes are viable, but display various neurological phenotypes (Haussmann et al. 2016; Lence et al. 2016; Kan et al. 2017; Lence et al. 2017; Haussmann et al. 2022). Alternatively, Mettl16 mediated alternative splicing could be tissue- or cell-type specific. The *Mettl16* enrichment in the fat body could be relevant to the growth defects observed. Also, due to the slightly increase of Mettl16 in neurons, alternative splicing might take place in only a subset of neurons. Importantly, the number of detected alternative splicing changes does not necessarily reflect the biological importance of Mettl16. Changes in a limited set of genes could still contribute to substantial developmental or neuronal defects.

However, we also identified genes where Mettl16 affected splicing efficiency of constitutive exons. For the selected genes examined by RT-PCR, we observed a reduction in splicing efficiency of constitutive exons and this effect could be rescued partly by the presence of copy of Mettl16^CD^, which is catalytically dead. These results show that Mettl16 contributes to general splicing of constitutive introns, and at least part of this function can occur independently of its methyltransferase activity. Regulation of splicing at the level of efficiency is not well understood, but in case of the *Drosophila* transcription factor *erect wing* (*ewg*) is used to regulate its activity during development (Koushika et al. 1999). Intriguingly, *ewg* regulation by the RNA binding protein ELAV is conserved in distantly related *D. virilis* without conservation of the primary sequence indicating that combinatorial interactions of splicing regulators can overcome sequence degeneracy (Haussmann et al. 2011; McQuarrie and Soller 2024; Dix et al. 2026). Accordingly, this might explain why concentrations of core splicing factors like U6 and other snRNAs fluctuate during development (Lu and Matera 2014), but might consequently result in changes of splicing efficiency.

The partial rescue by catalytically dead Mettl16^CD^ provides further evidence for a methyltransferase-independent function. Although this protein failed to restore U6 methylation to control levels, it partially restored U6 snRNA abundance and organismal fertility. A methyltransferase-independent role of Mettl16 has also been reported in mammalian cells, where it promotes translation through interactions with translation-initiation factors and ribosomal RNA (Su et al. 2022). Our findings suggest that Mettl16 can also contribute to nuclear RNA regulation independently of methylation. One possibility is that catalytically dead Mettl16^CD^ retains RNA or protein binding activities that help maintain U6 levels. Nevertheless, the incomplete rescue suggests that its catalytic activity is still required for full biological function. Intriguingly, the U6 snRNP complex is extensively remodelled before participating in splicing (Montemayor et al. 2018). It thus seems, that presence of Mettl16 is required for generating a mature and functional U6 snRNAP complex that is splicing competent independent of its catalytic activity.

Previous work showed that Amus contributes to U6 snRNA capping and stability in *Drosophila* (Peng et al. 2023; Song et al. 2026). In human cells, METTL16 also associates with proteins involved in early U6 snRNA biogenesis, including La, LARP7 and MEPCE (Warda et al. 2017). Here, our results solidified that Amus associates with Mettl16 in vivo and in vitro by complementary IP, GST pull-down, and yeast two-hybrid assays. Together, these results suggest that Mettl16 may contribute to U6 maintenance through its association with Amus in capping of U6 snRNA. However, whether this interaction affects U6 snRNA capping, maturation or turnover requires further experiments.

In our study, we observed reduced U6 snRNA levels in *Mettl16* loss of function mutants and demonstrate that increasing U6 snRNA copy number can partially rescue mutant phenotypes. Intriguingly, despite being a core part of the spliceosome, U6 snRNA levels vary between tissue in *Drosophila*. Varying U6 snRNA levels have also been found in human tissues and cancer cell lines (Lou et al. 2015). Apart from this, we further show that catalytically dead Mettl16^CD^ can partially restore U6 snRNA abundance and its biological function, indicating that the contribution of Mettl16 to U6 snRNA expands beyond m6A deposition. Besides, reduced U6 snRNA levels could arise from changes in RNA synthesis, maturation or degradation. Measuring U6 turnover and examining its association with U6 snRNA associated factors would help identify the underlying mechanism.

Together, our findings suggest that Mettl16 supports U6 snRNA function through both m6A-dependent modification and methyltransferase-independent roles to U6 snRNA regulation, providing a possible link between RNA processing and its developmental, reproductive and neuronal functions in *Drosophila*.

## Methods

### Drosophila husbandry and genetics

Flies were maintained at 25°C under a 12 h light–12 h dark cycle. Food contains standard cornmeal–yeast medium composed of 1% agar, 2% yeast, 7% dextrose and 8% cornmeal (w/v), supplemented with 2% (v/v) of a 10% Nipagin stock solution in ethanol. All flies were maintained under the same conditions, and the genotypes used for each experiment are indicated in the corresponding Figure legends. The w^1118^ stock was used as the wild-type control. A chromosomal deficiency of the *Mettl16* region *Df(2R)Exel7135* (stock #7879) and U6 region *Df(3R)ED6220* (stock #9211) were obtained from the Bloomington Stock Center, Indiana, USA.

The Mettl16 mutants were generated by a transgenic CRISPR-Cas9 approach. U6-driven sgRNA expressing flies were crossed with vasa-driven Cas9-expressing flies. The G0 flies were mated to flies with balancers, and the mutations were screened from F1 progenies by PCR and sequencing. The sgRNA-targeted sequences for Mettl16 mutagenesis are 5’-GCATTTTGGTCAACTCACGA**AGG** and 5’-TGCGTGCGTAACACATTACG**TGG** with the PAM sequence in bold. All mutations were verified by PCR amplification followed by sequencing.

### Transgenic constructs

To generate *Mettl16* transgene constructs, a 5.7-kb genomic fragment (nts 15147002-15152709) containing the *Mettl16* gene and its flanking regulatory sequences was amplified from wild-type genomic DNA and cloned into the vector *pUAST-attB*. To facilitate the subsequent analyses, a GFP coding sequence was inserted just upstream of the STOP codon of *Mettl16* using bacterial recombineering. On the basis of the genomic transgene, the catalytically dead mutant of *Mettl16* (*Mettl16CD*) was generated by site-directed mutagenesis, replacing residues 189-191 (PPF) with AAG. A 2.2-kb genomic fragment (nts 24555292-24557500) containing 3 U6 gene copies and its flanking regulatory sequences was amplified from wild-type genomic DNA and cloned into the vector *pUAST-attB*. All the DNA constructs were verified by sequencing. The *attP* landing sites at 75A10 and 25C were chosen for site-specific integration of various *Mettl16* and U6 transgenes respectively. The U6 transgene was introduced onto an *Mettl16*-mutant chromosome by meiotic recombination. *UAS Mettl16* lines were generated by cloning the *Mettl16* coding region from cDNA prepared according to the manufacturer’s instructions (Haussmann et al. 2011) into *pUC 3GLA UAS* which contains an N-terminal HA epitope tag and an *attB* site for integration (Haussmann et al. 2019). Transgenic flies were generated by phiC31 mediated insertion at *attP40* and *attP2* sites as described (Zaharieva et al. 2015).

### Developmental timing, body weight measurement and fertility assay

Flies heterozygous for various *Mettl16* allelels (*Mettl16^26-2^; Mettl16^gj1^; Mettl16^df^*) were crossed and raised at room temperature. Eggs were collected every 2-4 h and kept in bottles. Adult progenies were scored every 12 hours until all the flies have eclosed. The eclosion kinetics were plotted based on the number of flies that eclosed at each time points. The time point with 50% eclosion rate was determined by linear interpolation between the two adjacent time points spanning 50% cumulative eclosion using Prism 9.0.

For body weight measurement, 30 adult males and 20 adult females were collected and weighed separately. The average weight per fly was calculated by dividing the total weight by the number of individuals. At least four biological replicates were performed for each genotype.

To assess fertility, individual male and female flies of the indicated genotypes were crossed with wild-type flies. According to the number of progenies generated, the tested flies were classified as fertile (>50 progeny), weakly fertile (<20 progeny) and sterile (no progeny).

### Negative geotaxis and body weight analysis

Negative geotaxis assays were done as described (Haussmann et al. 2022). Briefly. flies with same age were transferred into vertical tubes and gently tapped to the bottom. Their upward movement was recorded, and climbing speed was calculated as the distance travelled divided by the elapsed time. For body weight measurements, age-matched males and females were collected and weighed separately in groups of 50 flies using an analytical balance. The average body weight per fly was calculated by dividing the total weight by the number of flies in each group. Each assay was performed with 3 independent biological replicates.

### FISH, IF and microscopy

Female adults expressing Mettl16-GFP were feed with yeast for 24h, then ovaries were dissected in PBS and followed by DAPI staining for 10 min. Localization of Mettl16-GFP was observed under Zeiss LSM880 confocal microscope. FISH analyses of U6 on ovary was performed according to published protocol (Nizami et al., 2015). The DNA probes labelled with Cy3 were synthesized by Saigon Biotech in China, the sequence is: 5’-ATG TGG AAC GCT TCA CGA TTT TGC GTG TCA TCC TTG CGC AGG.

### RNA-seq and analysis

Total RNA was extracted from third-star larvae with a standard TRIzol reagent-based method. RNA samples were used for library preparation and sequencing. The resulting sequencing reads were aligned to the Drosophila melanogaster reference genome (dm6). Differential gene expression and alternative splicing analysis in Drosophila Mettl16null mutants compared to wild-type was done using the limma-voom pipeline (Law et al. 2014; Ritchie et al. 2015) implemented through iDEP (Ge et al. 2018) and rMATS as described for genes expressed at 1 transcript per million (TPM) or above, respectively (Haussmann et al. 2022; Dix et al. 2026). GO analysis was performed using DAVID. Intron retention (IR) was calculated as (U5 + U3)/(U5 + U3 + 2S), requiring S ≥10 or both U5 and U3 ≥5, with at least one supported replicate per condition. Global IR distributions were compared between wild type and mutant across all eligible introns and by intron length (≤500 or >500 nt) using Wilcoxon rank-sum tests with Holm correction. Associations with the intron position-4 nucleotide, intron length and genotype were examined using mixed-effects logistic regression and likelihood-ratio tests, defining retention as IR >1%. Tissue-expression enrichment of genes showing increased IR was assessed using FlyAtlas and Fisher’s exact tests. To account for genes with multiple introns, 10,000 random intron sets of matched size were sampled from the eligible background and collapsed to unique genes. Empirical enrichment P values were adjusted using the Benjamini–Hochberg procedure.

### RNA extraction, Northern blotting, RT and RT-qPCR

3 μg of Total RNA extracted using TRIzol reagent was separated on urea-PAGE gel and then transferred onto nylon membrane according to standard Northern blot protocol (Peng et al., 2023). RNA bands were detected by DNA probes labelled by biotin, the probe of U6 had the same sequence as that used for FISH. The U1 probe is 5’-GAATAATCGCAGAGGTCAACTCAGCCGAGGT, and the 5S probe is 5’-GGACGAGAACCGATGTATTCAGCGTGGTATGGTCGTTGGC.

Total RNA was extracted from larvae or adults with TRIzol reagent and reverse-transcribed using PrimeScript Kit from TaKaRa (RR047A). For RT-PCR, the resulting cDNA was used as the template for PCR amplification with gene specific primers. The PCR products were separated by agarose gel electrophoresis. Band intensities were quantified by ImageJ and the relative abundance of unspliced isoform was calculated as a percentage of total band intensity. Quantitative RT-PCR was performed using SupRealQ Purple Universal SYBR qPCR Master Mix (Vazyme, Q412) on a real-time PCR machine (QuantStudio 5 by Applied Biosystems). Primers were listed in table S.

### In vitro methylation reaction and m6A detection

Mettl16^WT^ and Mettl16^CD^ full-length proteins tagged with 6 His at its C terminus were expressed in E.coli by IPTG induction, and purified using nickel resin-based native purification method. Wild-type U6 and its A43 mutant were transcribed in vitro using T7 RiboMAX™ Express Large Scale RNA Production System (Promega, P1320). In vitro methylation reaction was performed according to previous studies (Haag et al., 2017). Briefly, purified proteins were incubated with RNA and SAM in 1X reaction buffer (50 mM Tris–HCl pH 7.4, 5 mM MgCl2, 1 mM DTT, 50 mM NaCl) at room temperature for 2 h. The reaction products were separated by 8% urea-PAGE gel. The gel was stained with SYBR Green prior to RNA transfer onto a nylon membrane. Then the membrane was blocked with 3% BSA in PBST at room temperature for 2h, and m^6^A signals was detected by immunoblotting using an anti-m^6^A antibody (SYSY, 202 003) followed by blotting with HRP coupled secondary antibody. For in vivo m6A signals detection, total RNA was separated by 8% urea-PAGE gel, and the U6 bands was detected by Northern blot. The membrane was subsequently stripped and re-probed for m^6^A detection as described above.

### Antibodies and immunoprecipitation

A Rabbit anti-Mettl16 sera was raised against the full-length protein purified from *E.coli*, and used in Western blotting at a dilution of 1:1000. An anti-Amus antibody was described in a previous study (Peng et al. 2023).

Adult females expressing Mettl16-GFP (this study) or Amus-GFP (Peng et al. 2023) were feed with yeast for 24h at room temperature. About 100 females were homogenized with 1 mL lysis buffer (50 mM Tris-HCL, 150 mM NaCL, 0.5% NP40) with 1 mM PMSF and 1X protease inhibitor (Sigma, 04693132001), and incubated on ice for 30 min. The lysate was cleared by centrifuging at 18,000G for 10 min at 4℃. The resulting supernatants were incubated with anti-GFP nanobody agarose beads (KTSM1301, AlpaLifeBio) for 2h at 4℃ with the presence of 2 µM RNase A. The beads were washed four times with 1 mL lysis buffer, the immunoprecipitated proteins were eluted with 1 SDS sample loading buffer and analyzed by Western blotting with the indicated antibodies.

### GST pull-down and Yeast two-hybrid

The full-length cDNA of Mettl16, Amus and GST were cloned into the vector of pET-28a. For subsequent purification, Mettl16 was tagged with GST at the C terminal just before the stop codon. On the basis of Mettl16-GST plasmid, mutations were introduced at the predicted interaction interface by substituted five residues (R36, Q40, L43, N44, V47) with glycine and generated Mettl165G-GST plasmid. All of these plasmids were verified by sequencing and transformed into BL21(DE3) competent cells. Protein was purified from bacteria using a standard IPTG-based induction and glutathione resin (Cytiva, 17075605)-based purification method. Purified GST, Mettl16-GST and Mettl165G-GST was immobilized on glutathione beads and then incubated for 3h at 4℃ respectively with lysates prepared from bacteria expressing Amus. The beads were then collected and washed three times; the bound proteins were eluted with reduced glutathione (GSH). Eluded proteins were subjected to SDS-PAGE analysis.

For yeast-two-hybrid, the full-length cDNA of *Mettl16* and *Amus* are amplified by PCR and cloned into *pGADT7* and *pGBKT7* plasmids respectively. Briefly, *pGADT7-Mettl16* and *pGBKT7-Amus* plasmids were co-transformed into the Y2HGold yeast strain. Transformants selected on SD/-Leu/-Trp medium were spotted on SD/-Leu/-Trp/-His plates to assess protein-protein interactions.

### Statistical analysis

Statistical analyses were performed using GraphPrism11 software. Differences between two groups were analysed using Student’s t-test, while comparisons among multiple groups were performed using one-way ANOVA followed by Tukey’s multiple-comparison tests.

## Supplementary information

Supplementary information includes Supplementary Figures 1-6, and Supplementary Tables 1-3.

## Acknowledgements

We thank D. Scocchia for help with cloning, FlyORF for fly injections, the Bloomington stock center (NIH funding: P40 OD018537) for fly stocks and the Manchester fly facility for fly food. We thank Dr. Jiyong Liu at the Guangzhou Medical University for sharing flies expressing sgRNA before publication.

## Authors’ contributions

Y.R. and M.S. conceived and directed the project. W.H., J.G., D.H., X.T., J.X. performed biochemical, molecular, and genetic experiments. R.A. and R.D. and Q.H. carried out sequence analysis. W.H. Y.W.T., M.S. and Y.S.R. analysed data and wrote the manuscript. W.H., T.H., M.S., and Y.S.R. secured fundings. All authors read and approved the final manuscript.

## Availability of data and materials

All data generated or analysed during this study are included in the supplementary information files. Sequencing data have been deposited in GEO under GSE271111.

## Declarations

Ethics approval and consent to participate Not applicable.

## Consent for publication

Not applicable.

