## Supplementary material for "Mettl16 regulates U6 snRNA function through m^6^A-dependent and independent mechanisms in *Drosophila*": Suppl Figs 1-6

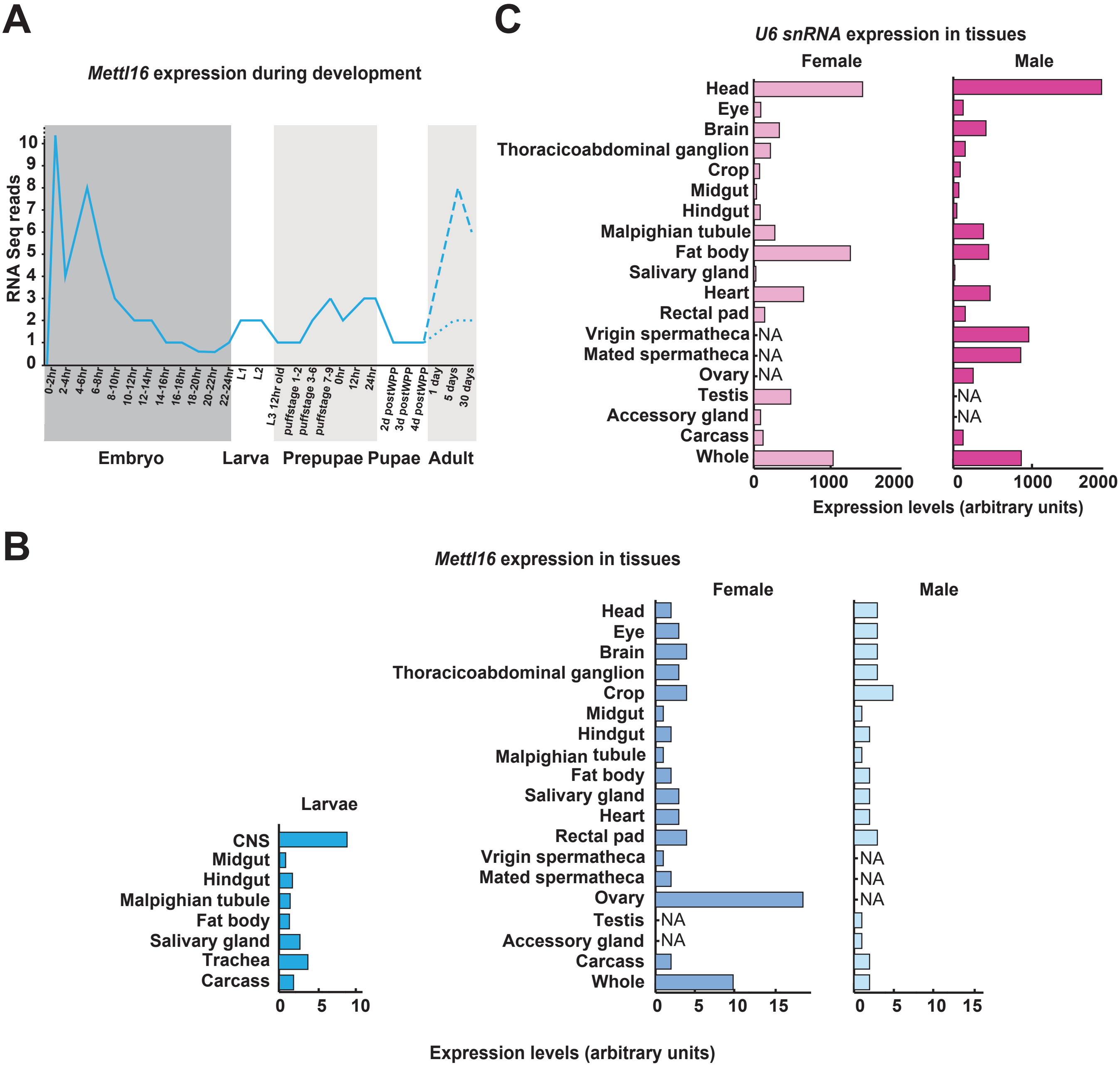


**Figure S1. *Drosophila Mettl16* and *U6 snRNA* expression profile.**
A and B) Mettl16 expression profile during development from RNAseq (A) or in various tissues from microarrays (B) (from flybase.org). C) U6 snRNA expression profile in various tissues from RNAseq (from flybase.org).

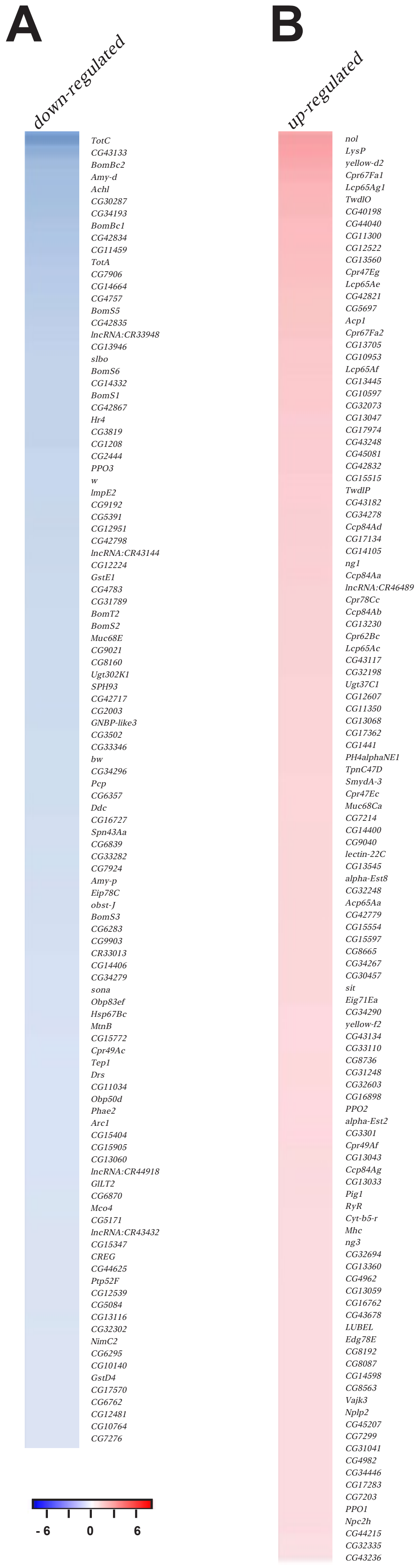


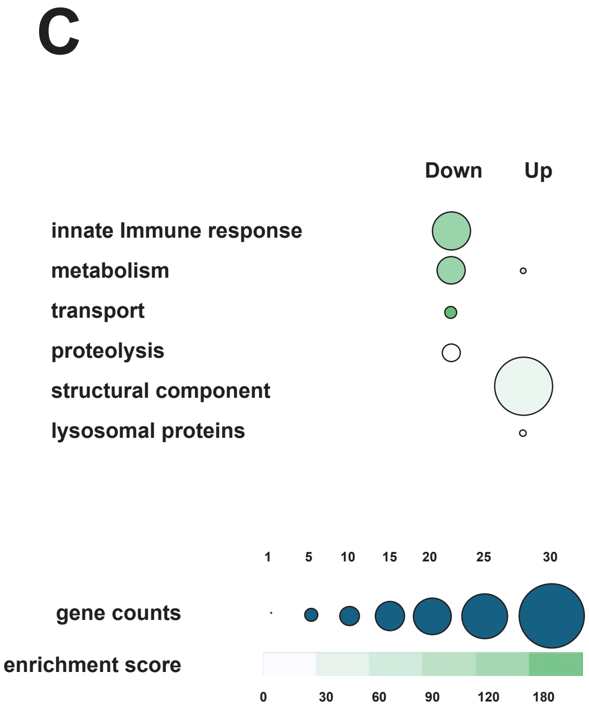


**Fig. S2: Mettl16 tunes metabolic gene expression.** (A, B) List of genes differentially regulated in *Mettl16*$^{26-2}$ mutants. Hierarchical clustering of normalized expression levels of up-regulated (A) and down-regulated (B) genes in homozygous *Mettl16*$^{26-2}$ mutants with heterozygous deletion of all three U6 snRNAs compared to *Mettl16*$^{26-2}$ mutants over CyO as control, or rescued with a transgenic insertion of U6 snRNA in the mutant genotype. Down-regulated genes are visualized as blue and up-regulated genes as red (fold change of mutant vs control, $p<0.05$).

(C) Bubble chart showing gene counts and enrichment scores for gene ontology terms identified in upregulated and downregulated genes.

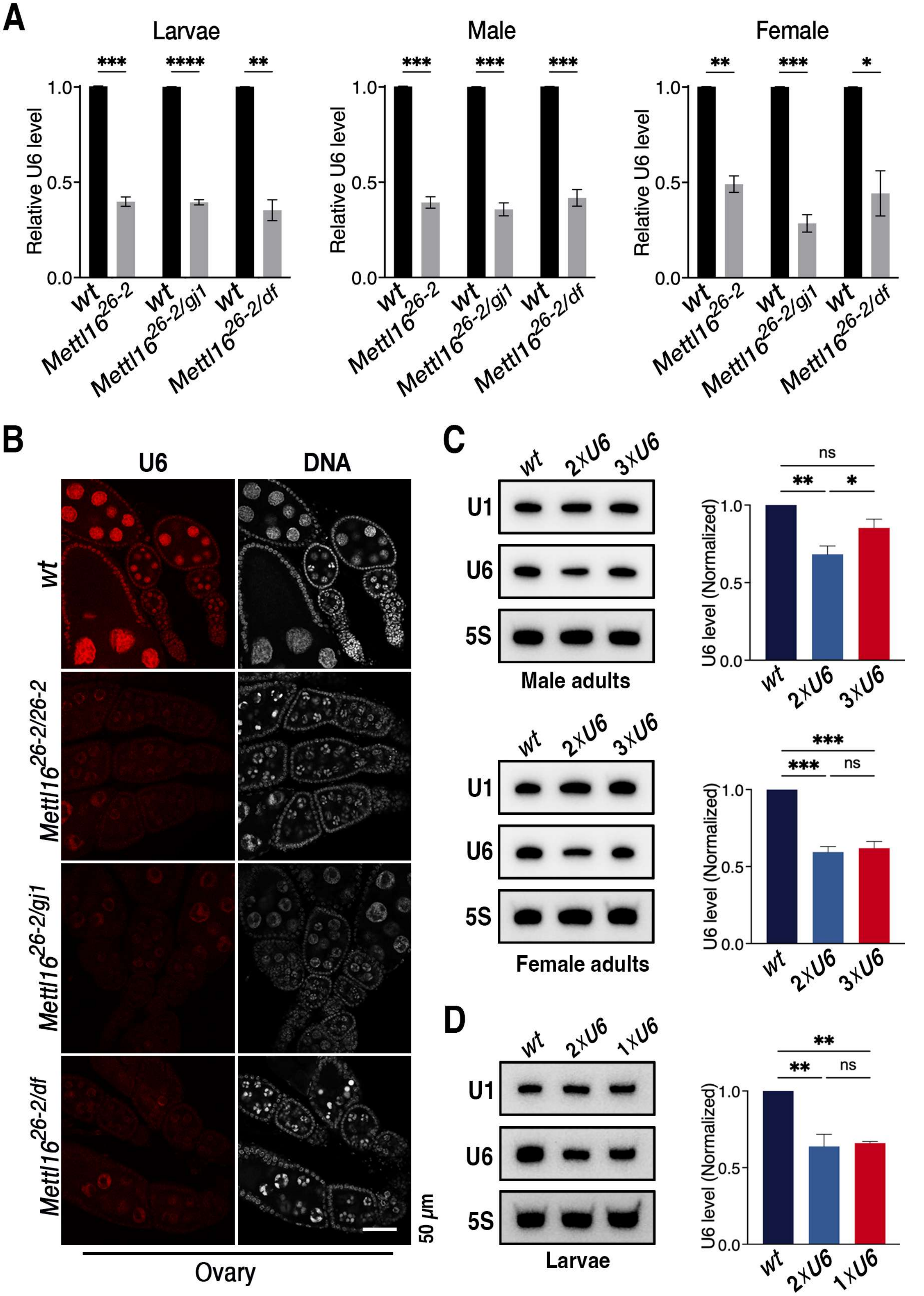



**Figure S3. Reduced U6 snRNA levles in *Mettl16* mutants.**

A) RT-PCR showing U6 snRNA levles in 3rd instar larvae (left), male adults (middle) and females (right) of *Mettl16* allelic null combinations as indicated and quantified of means with standard error (n=4, * $p<0.5$, ** $p<0.01$ and *** $p<0.001$).

(B) Representative RNA-FISH image of U6 in ovaries from wild type ($\text{Mettl16}^{26-2/+}$), Mettl16 mutants ($Mettl16^{26-2}$, $Mettl16^{26-2/Mettl16gj1}$ and $Mettl16^{26-2/Df}$). U6 is shown in red and DNA in white. Scale bar, 50 µm.

C and D) Northern blots of control and$Mettl16^{26-2}$ null mutants with 2 or one copies of U6 snRNAs. Quantification of means with standard error is shown on the right (n=4, * $p<0.5$, ** $p<0.01$ and *** $p<0.001$).

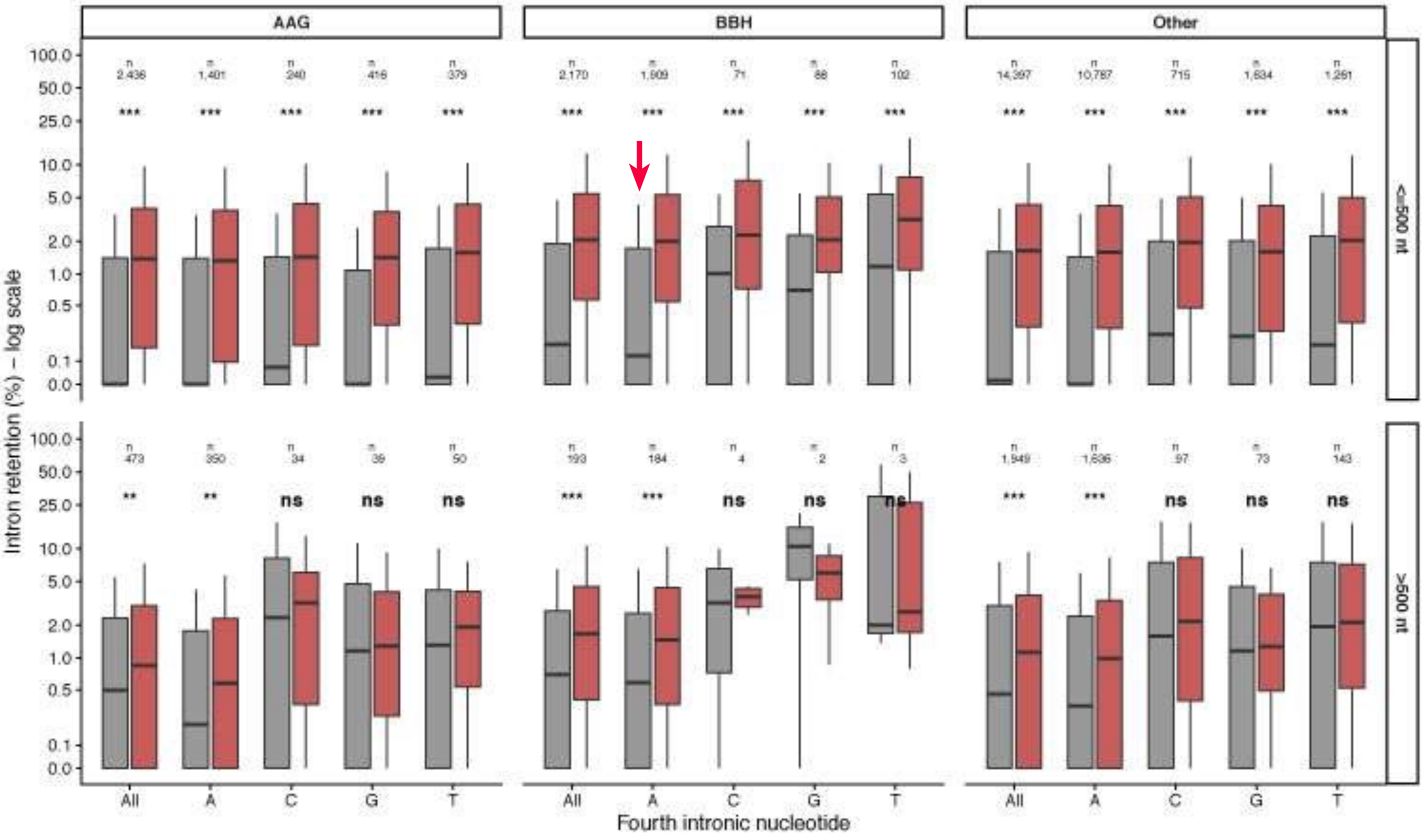



**Figure S4. Intron retention depending on 5’ splice site context.**
Intron retention was quantified in wild type (grey) and Mettl16 null mutants (red) depedning on intron size ( 500, top and >500 bottom) depeding on U5 base-pairing capacity (AAG for three, left, BBH for none, middle and one or two right) according to position four of the splice site that can base-pair with m6A if U6 is methylated. (* $p<0.05$, ** $p<0.01$, *** $p<0.001$). The red arrow indicates BBH-A introns, which splice substantially more efficiently in the presence of Mettl16.

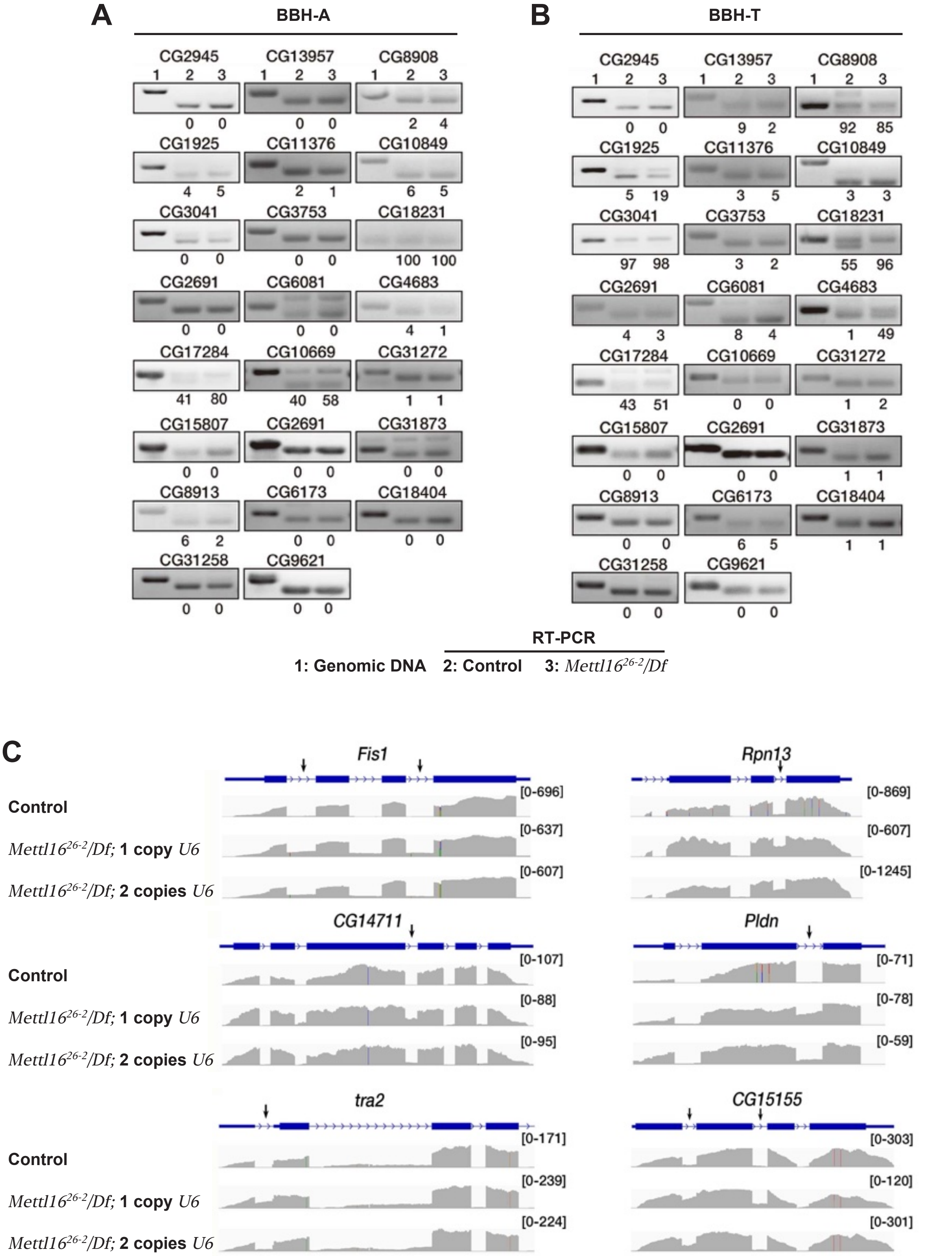


**Figure S5. Splicing of constitutive introns.**

(A and B) RT-PCR analysis of constitutive intron splicing of BBH-A (A)and BBH-T type introns (B) showing little impact of posion four on splicing efficiency.

(C) IGV genome browser depiction of seqeuncein gread depth displaying intron retentionof non-BBH-A (Fis1, Rpn13, Pldn, tra2 and CG15155) genes and a BBH-A gene (CG14711-3).

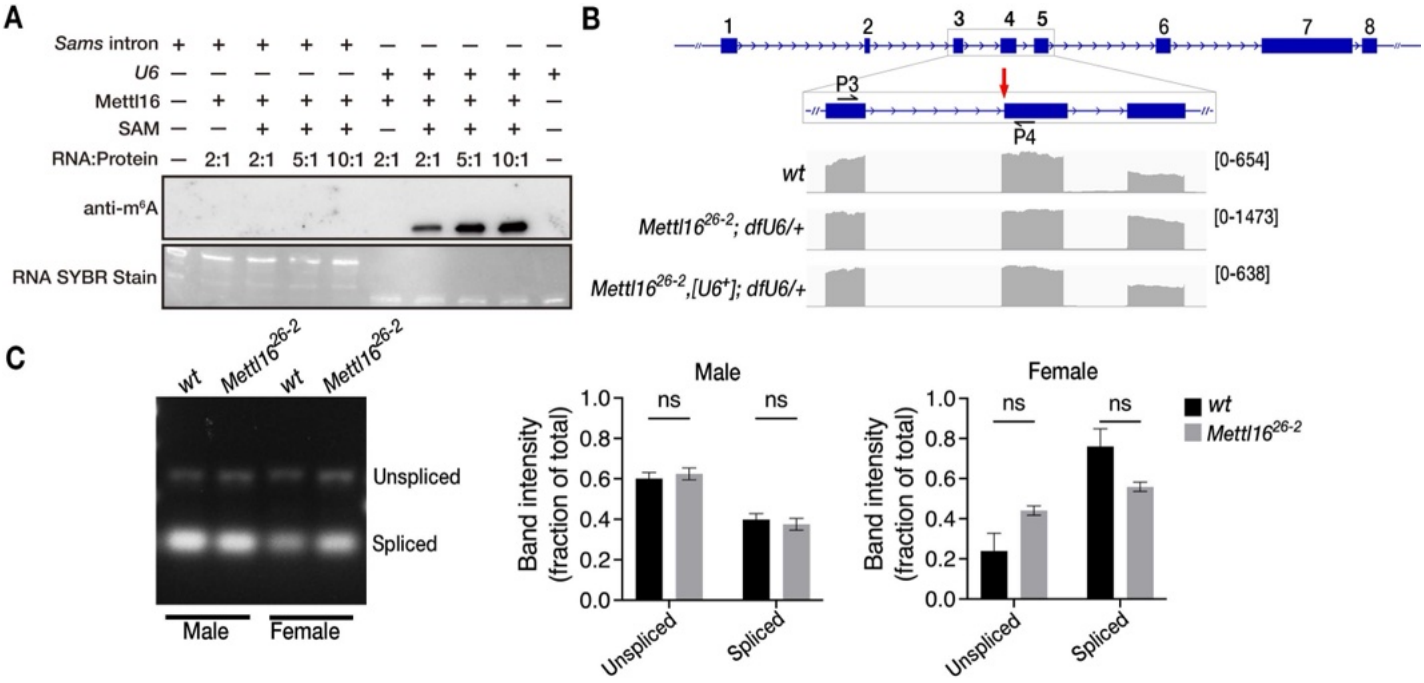



**Figure S6. Drosophila SAM-synthase is not regulated by Mettl16.**
(A) In vitro methylation assay of Sams introns and U6 snRNA. (B) Gene model of Sams. (C) RT-PCR of Sams intron 3 in Mettl16 null mutants and quantification showing means with standard error (n=3).
